# Sleep spindles organise transient high-entropy cortical states that support human memory consolidation

**DOI:** 10.64898/2026.12.10.773146

**Authors:** Alex Chatburn, Hayley Caldwell, Kurt Lushington, Zachariah R. Cross

## Abstract

While it is established that NREM oscillatory activity supports memory consolidation, the role of aperiodic activity in sleep-based memory consolidation is unclear. Relatedly, recent works have highlighted issues with the replicability of findings linking oscillatory features of NREM sleep with episodic memory. Here, we link sleep spindle-locked aperiodic activity with Shannon entropy, memory outcomes and task-evoked potentials. Twenty-six participants (23F; median age = 21) completed an associative memory task, with immediate and delayed recognition tests either side of a 120-minute afternoon nap. Sleep spindles were detected from NREM stage 2 sleep. Aperiodic activity was sampled before, during and after detected spindles. We revealed that sleep spindles modulate aperiodic activity, whereby there is an increase in neuronal excitability post spindle events. This increase in excitability was strongly associated with increases in Shannon Entropy and was predictive of both behavioural memory outcomes and evoked potentials related to attention, schema-conformance and episodic recollection. Collectively, these results highlight the importance of considering aperiodic activity in understanding the effects of sleep on human memory consolidation.

## Introduction

While the behavioural effects of sleep on human memory are established in the literature (Diekelmann & Born, 2010a; Rasch et al., 2007; Rasch & Born, 2013a; Tononi & Cirelli, 2014), recent work has highlighted difficulties in understanding the functional roles of specific neural signatures in the sleep electroencephalogram (EEG) in terms of sleep associated memory benefits (Chatburn et al., 2014; Cordi & Rasch, 2021b, 2021a; Göldi & Rasch, 2019; Németh et al., 2024a; Wick & Rasch, 2023a). This is problematic in understanding both the functions of sleep, and in developing a comprehensive model of how sleep impacts human episodic memory, as the field is presently without robust evidence on which sleep EEG markers are critically important in the consolidation of memory. This leaves room for additional potential mechanisms or markers to be at play; one of which is the aperiodic component of the EEG.

Recent developments in understanding aperiodic (non-oscillatory) neural activity during sleep (i.e., ‘background’ neurophysiological activity, previously discarded as noise but reflective of the ratio of excitability and inhibitory neuronal activity; Chatburn et al., 2024; Cross et al., 2025; Helfrich et al., 2019, 2021; Höhn et al., 2022; Lendner et al., 2023) may allow for a more complete understanding of the mechanics of sleep-based memory consolidation. It has recently been suggested that oscillatory markers — necessarily low entropy, high synchrony states — of sleep-based memory consolidation serve as messenger signals. These messenger signals may facilitate operations of memory encoding, storage and transformation to occur in (high entropy, low synchrony) aperiodic states following oscillatory events. This function has been most recently suggested for sleep spindles (Helfrich et al., 2021). While aperiodic activity in sleep has been linked with memory outcomes, so far, this has only been shown in downscaling-like processes in REM and not NREM sleep (Lendner et al., 2023), and has not been linked with sleep microstructure. Further extending these results may allow for a more complete understanding of sleep-based memory consolidation, and could explain how sleep benefits memory, despite the disparate findings on the roles of NREM sleep oscillatory phenomena.

To this end, we investigated the functional significance of spindle-locked aperiodic activity for sleep-based memory outcomes. Aperiodic slopes were sampled before, during and after detected sleep spindles occurring in an afternoon nap during an associative learning memory paradigm. Our data demonstrate that sleep spindles alter aperiodic activity, resulting in an increase in excitation, and a modulation of EEG spectral entropy. This change was predictive of memory following sleep, as well as event-related potential (ERP) components indicative of episodic recollection and schema conformance. These findings highlight an important role of the sleep spindle in modulating aperiodic activity, and of aperiodic activity in modulating the long-term storage and integration of human episodic memory.

## Methods

### Participants

Data for the present study were taken from the sleep condition of a previously-acquired dataset (Caldwell et al., 2026). Twenty-six individuals aged between 19 and 34 years (median age = 21; 23F) participated. The sample size was based on similar previous studies (Baena et al., 2021; Creery et al., 2015; Gibson et al., 2022). Subjects were fluent English speakers, had normal or corrected vision, and self-reported no hearing or sleep problems. Subjects were also right-handed, had no diagnosed psychiatric or sleep impairments, and had not taken recreational drugs in the last six months (Massand & Bowler, 2013; Nicholls et al., 2013; Weymar et al., 2010). Subjects were recruited via flyers posted around university campuses, social media, and an online subject recruitment system. Subjects received a $200 honorarium for their efforts. Adelaide University Human Research Ethics Committee granted ethics approval for this project (protocol no. 205130).

### Materials

#### Screening measures

Subjects were screened for sleep quality in the preceding month, chronotype, handedness and state sleepiness:

The *Pittsburgh Sleep Quality Index (*PSQI; Buysse et al., 1989) was used to ensure that all subjects had obtained adequate sleep in the month prior to participation. The PSQI is a 19-item survey which screens for difficulties in obtaining and maintaining sleep. It has solid internal consistency and high test-retest reliability (Backhaus et al., 2002; Carpenter & Andrykowski, 1998).

The *Morningness-Eveningness Questionnaire (*MEQ; Horne & Ostberg, 1976) was used to screen subjects with extreme dispositions towards morningness (≤30) or eveningness (≥70). The MEQ is a 19-item, self-report survey with high internal consistency and test-retest reliability (Li et al., 2011; Pišljar et al., 2019).

Subjects were screened for handedness using the *Flinders handedness survey* (FLANDERS; Nicholls et al., 2013) Subjects with scores indicative of preferential left-handedness were excluded from participation.

Finally, the *Karolinska Sleepiness Scale* (KSS Åkerstedt & Gillberg, 1990) was used to assess state sleepiness. The KSS is a single-question, self-report measure that assesses current sleepiness, and is considered a gold standard measure of subjective sleepiness, and has higher predictive validity for various measures of alertness than any other sleepiness measure, including reaction time (*r* = .57), number of lapses on the PVT (*r* = .56).

#### Stimuli

Study stimuli were word-object paired associates. Objects were 104 images, taken from sets 2-4 of the Mnemonic Similarity Task (Stark et al., 2019), and were rated as having false alarm rates below chance level. For each object, the similar object from the MST was included in a separate word-object pair. Word stimuli were taken from the Affective Norms for English Words dataset (Warriner et al., 2013) and were selected to be of moderate valence and arousal rating (i.e., 3.5–6.5 in our sample; total range in dataset 1-9). Words were pre-recorded and presented at approximately 70dB to participants using the voice of a native speaker of Australian English. All participants were presented with the same pairs, but in randomised order. Different sets of paired associates were used between conditions.

### Procedure

Participants undertook the memory task and sleep/wake conditions at the laboratory. The night before each condition, subjects were asked to wake up one hour earlier than usual, in order to increase the likelihood of NREM sleep (Gibson et al., 2022). Subjects were seated in front of a computer and were fitted with an appropriately sized EEG cap. Note that data for the present analysis were taken from a larger study (Caldwell et al., 2026), featuring retrieval training, restudy, sleep and wake interventions. For the present study, only data from the sleep group was analysed.

The paired associates task was presented in OpenSesame v3.3.10 (Mathôt et al., 2012). For a schematic of the task, see Figure 1. Following learning and immediate recognition testing, subjects in the sleep condition were given a 120-minute sleep opportunity in a quiet, darkened bedroom with continuous EEG. White noise was played at 37dB throughout the sleep opportunity to minimise environmental arousal. Sleep opportunities were monitored from an adjacent control room. Following the sleep condition, participants were given 45 minutes of free time, in which they were supervised while performing light activities, such as reading neutral material.

**Figure 1.**
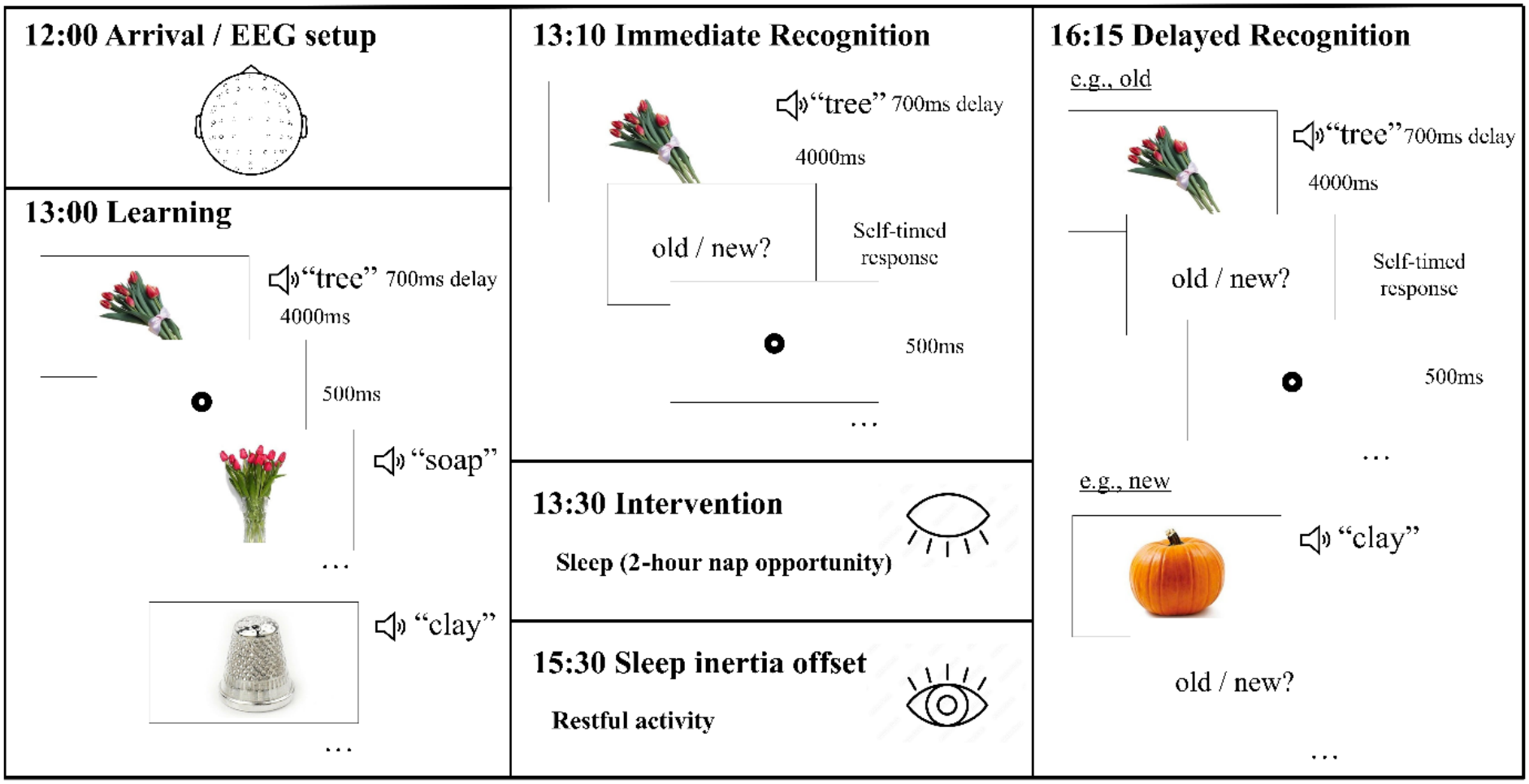
Experimental design. *Note:* data were retrospectively analysed from a larger dataset which included retrieval training and restudy conditions. These are not included in the present analysis. 12:00. Subjects arrived at the laboratory and were fitted with an EEG cap. 13:00. In the learning phase, subjects were exposed once to each of the object-word pairings. 13:10. Subjects underwent immediate recognition testing, to distinguish between original (old) and rearranged (new) pairings, based on the pairings presented during learning. An example of an old pairing is shown here. 13:30. Subjects underwent 120-minute nap opportunity. 15:30. Subjects experienced a 45-minute break involving restful activity for sleep inertia offset. 16:15. The delayed recognition task involved the same procedure as the immediate recognition task, where subjects distinguished between old and new pairings of the objects and words. This includes an example of an old pairing, new pairing with a different object to the object paired with the original word, and a new pairing with a similar object to the object paired with the original word.

### EEG

EEG was measured across the experimental phases and the nap using a 64-channel passive electrode BrainCap-SLEEP with Ag/AgCl electrodes positioned according to the modified 10–20 system (Jasper, 1958). Electrooculographic activity was measured via two electrodes embedded in the cap, positioned approximately 1 cm diagonally away from the outer canthus of each eye. Electromyographic activity was measured via three electrodes (two placed above, and one between the subglottic muscles). Electrocardiographic activity was measured by one electrode placed above the heart. Two BrainAmp amplifiers (DC system, sampling rate 500 Hz) were used in combination with BrainVision Recorder software for output recording. Impedances were kept below 10 kΩ.

### EEG preprocessing

Data were entered into MNE-python (Gramfort et al., 2013) for preprocessing and subsequent analysis. Data were resampled to 100 Hz for event detection and entropy analysis and were re-referenced to linked mastoids. For ERP analyses, data were resampled to 250 Hz. All data were bandpass filtered (0.3 – 30 Hz) using a finite impulse response filter with a hamming window. For ERP analysis, data were subjected to independent component analysis (ICA) using the *fast-ica* method. Data were additionally cleaned with the *autoreject* package (Jas et al., 2017) to repair or reject noisy channels and trials. Sleep scoring of EEG data during the sleep intervention was performed as per established procedures (Berry et al., 2017). For subsequent analyses, channels were divided into sagittal planes (i.e., anterior, central, posterior) from front to back, and lateral planes (i.e., left, midline, right) from left to right, based on their position on the scalp.

### Memory recognition accuracy

To assess behavioural performance, d-prime (d’) was calculated in *R* v.4.5.2 (R Core Team, 2025) using the *Psycho* package (Makowski, 2018). d’ was calculated as the difference between z-transformed hits and false alarms in response to memory task items.

### Evoked potentials

Evoked potentials were computed across the scalp, time-locked to delayed recognition testing word onsets, using a window ranging from −100 to 1000ms pre-to-post event. Analyses focussed on P300 (0.25–0.45 s), N400 (0.35–0.50 s) and LPC (0.50–0.80 s) components, in response to correctly recognised old items at delayed testing, due to their association with attentional and memory processes. We did not specify *a priori* regions of interest for ERP analyses, calculating the potentials across the entirety of the scalp topography.

### Sleep spindle detection

Scored sleep studies were imported in MNE-Python and hypnograms were fit to the data via the *upsample to data* function in the YASA toolbox (Vallat & Walker, 2021). Artefact epochs in the sleep EEG were detected and rejected (*yasa.art_detect*) and sleep spindles were detected across all channels and all N2 and SWS epochs, using the *spindles_detect* function (Vallat & Walker, 2021), which is based on methods described in Lacourse et al., 2019. Individual spindle onset, duration and offset times were used to create windows for the analysis of aperiodic EEG and entropy in subsequent analyses. Pre- and post-spindle windows were defined as the 2000ms surrounding spindle onset and offset.

### Aperiodic EEG estimation and Shannon entropy

The aperiodic slope was estimated before, during and after detected sleep spindles using the Irregular-resampling Auto-spectral analysis (IRASA; Wen & Liu, 2016), as implemented in the YASA toolbox (Vallat & Walker, 2021). Spectral (Shannon) entropy was calculated using the *specral_entropy* function of the Antropy toolbox, which uses methods described by Inouye et al. (1991). Note that in the present analysis, we used normalised spectral entropy for analysis, with values represented between 0 and 1, where higher numbers indicate greater entropy.

### Statistical analysis

All data were analysed with linear mixed-effects models in *R* v.4.5.2 (R Core Team, 2025), as implemented in the *lme4* package (Bates et al., 2015). Modelled effects were estimated via the *effects* package (Fox & Weisberg, 2019) and plotted with *ggplot2* (Wickham, 2016)*. P*-value estimations were constructed using Type II Wald χ2-tests from the *car* package (Fox et al., 2012). All models were conducted with sum contrasts, such that all levels of categorical variables were compared to the grand average across all levels, and all continuous variables were scaled for standardisation to ease interpretation. Models predicting slope and entropy values around sleep spindle events were constructed using the formulae:

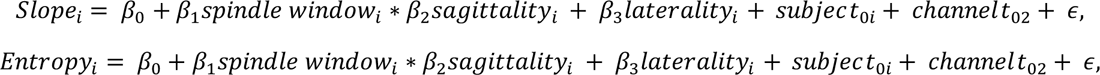

Where spindle window signifies the time window in question (pre, during or post sleep spindle), sagittality encodes anterior, central and posterior regions, and laterality encodes left, midline and right regions. Note the inclusion of random intercepts per subject and channel. Further models constructed to assess the effects of slope change across spindles (i.e., aperiodic slope post-spindle minus aperiodic slope pre-spindle) on evoked responses to learned items took the form:

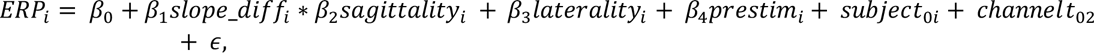

Where ERP indicates the evoked component in question (with separate models constructed for the P300, N400 and LPC). Please note the inclusion of mean prestimulus amplitude (–100 to 0ms) as a fixed factor, serving the function of traditional baselining of the evoked component (Alday, 2019). Finally, models assessing behavioural performance were constructed using linear regression, such that:

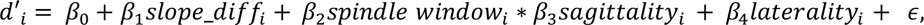

Where d’ indicates memory accuracy scores, spindle window indicates the time of sampling around the sleep spindle and sagittality and laterality encode scalp surface location of the sensor.

## Results

In a first step, we examined whether there were differences in aperiodic slopes across topographical regions and pre, during and post sleep spindle time windows. Linear-mixed effects modelling indicated a significant time window (pre/during/post sleep spindle) × sagittality × laterality interaction (*Χ*^2^(8) = 167.67, *p* <.001). Graphical depiction of this effect (Figure 2) shows that the aperiodic slope flattened following the sleep spindle, and that this flattening persisted (albeit at a smaller magnitude) following the sleep spindle.

**Figure 2.**
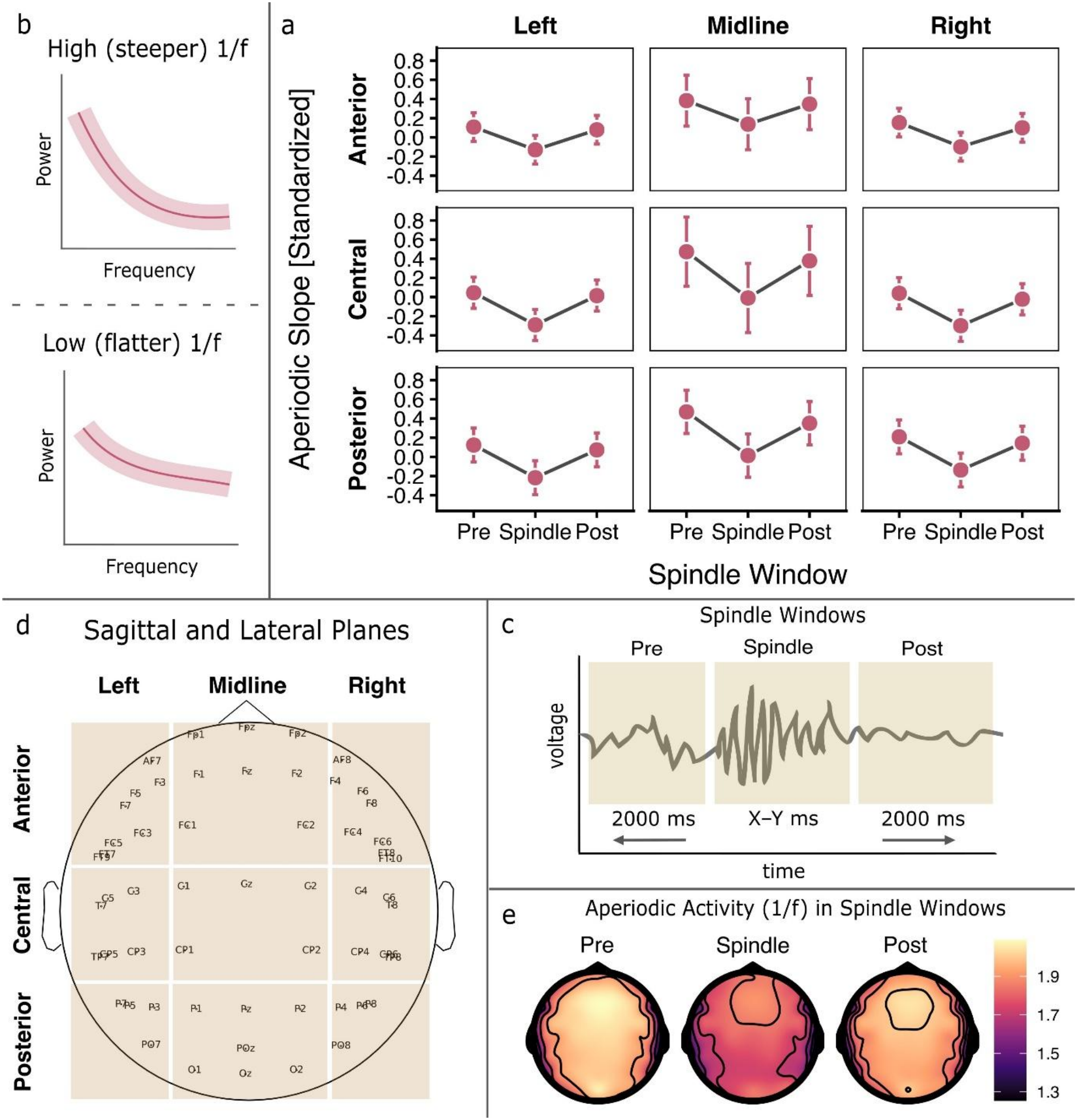
Output of statistical model predicting aperiodic slope across topographical regions. Note: a) Results of linear mixed model indicating topographical and spindle-window differences in aperiodic slope. Note that slope values are standardised; b) graphical illustration of a flat (top) and steep (bottom) aperiodic slope; note that flatter slopes have been relate to excitatory shifts in neuronal behaviour, and steeper slopes to inhibitory shifts; c) graphical depiction of sleep spindle time windows used for analysis; d) sagittal and lateral coordinates used for topographical effects; e) topoplots depicting aperiodic slope across spindle windows.

A second linear mixed model was constructed to assess changes in spectral entropy in the EEG signal around sleep spindles. This second model took the same form as the previous model, but with normalised spectral entropy as the outcome variable, and not aperiodic slope. This model similarly revealed a significant time window (pre/during post sleep spindle) × sagittality × laterality interaction (*Χ*^2^(8) = 4121.19, *p* <.001). Graphical depiction of this effect (Figure 3) indicated an increase in spectral entropy from pre-spindle which persisted following the spindle event.

**Figure 3.**
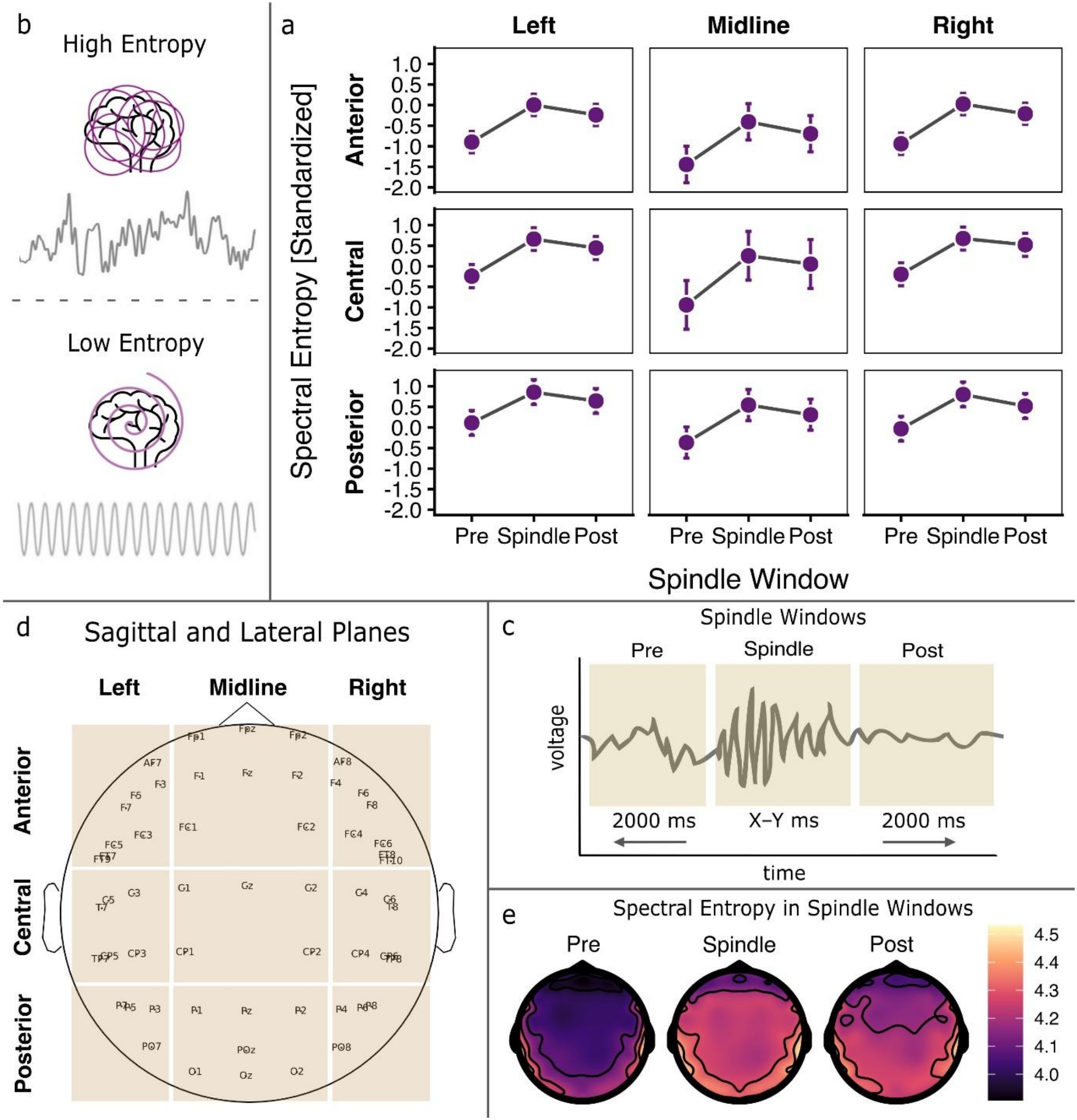
Output of statistical model predicting spectral entropy across topographical regions. Note: a) Results of linear mixed model indicating topographical and spindle-window differences in spectral entropy. Note that outcome values are standardised; b) graphical illustration of high and low entropic states in the EEG; c) graphical depiction of sleep spindle time windows used for analysis; d) sagittal and lateral coordinates used for topographical effects; e) topoplots depicting spectral entropy across spindle windows.

Taken together, aperiodic slopes and spectral entropy appear to modulate in similar fashions in response to the sleep spindle event. As a further analysis step, we correlated aperiodic slope and spectral entropy values across the scalp topography, averaging across all event timings (pre/during/post spindle). These correlations indicate a broad, inverse relationship between spectral entropy and aperiodic slope, such that flatter slopes (indicative of increased excitability in neuronal populations) were related to increases in spectral entropy (Figure 4a).

**Figure 4.**
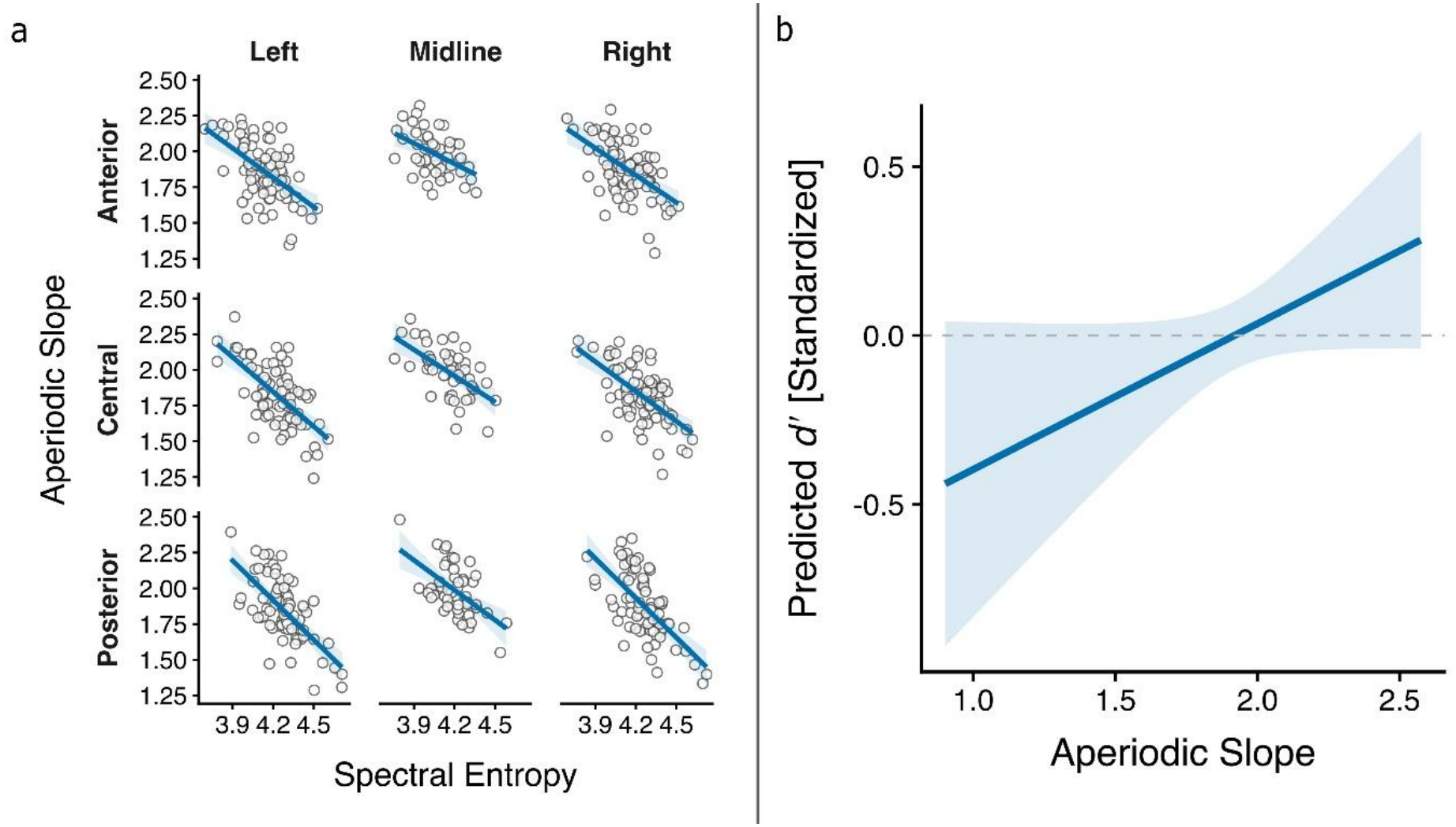
Correlations between aperiodic slope and spectral entropy average across scalp topography. *Note:* a) scatterplots depicting the correlation between spectral entropy and aperiodic slope across scalp regions; b) relationship between aperiodic slope post-spindle and memory accuracy (d’).

### Behavioural results

Given the established relationship between slope and entropy, further linear models were constructed to assess the relationship between slope changes around sleep spindles and memory performance. First, we modelled d’ scores as an outcome of spindle window, sagittality and laterality of electrode sensors. This model indicated a significant main effect of slope change on d’ (*Χ*^2^(1) = 45.63, *p* <.001; see Figure 4b). These results suggest that steepening of the aperiodic slope across sleep spindle events lead to improvements in episodic memory.

### ERP results

In addition to characterising the relationship between slope changes around spindles and memory outcomes, we also characterised how aperiodic modulations of spindle events relate to neural correlates of learned information. Thus, we subsequently analysed the how spindle-related aperiodic slope changes modulate evoked responses to memory items at delayed testing following the sleep period.

Three linear mixed models were constructed to test effects of aperiodic changes in the modulation of the P300, N400 and LPC waveforms. Analysis of the P300 indicated a significant interaction between slope changes across the spindle and sagittality *(Χ*^2^(2) = 24.99, *p* <.001), such that flatter slopes at anterior sensors, and steeper slopes at posterior sensors resulted in larger P300 amplitudes in response to items at delayed testing (see Figure 5a middle). Our analysis of the N400 indicated a significant interaction between slope change and sagittality (*Χ*^2^(2) = 39.39, *p =* .001), such that greater (i.e., more negative) N400 amplitudes resulted from flatter posterior slopes and steeper anterior (see Figure 5a left and bottom). Analysis of the LPC indicated a significant interaction between slope change and sagittality (*Χ*^2^(2) = 29.56, *p* <.001), such that greater LPC amplitudes were associated with steeper slopes at central and posterior sites, and with flatter slopes at anterior sites (see Figure 5a top right).

**Figure 5.**
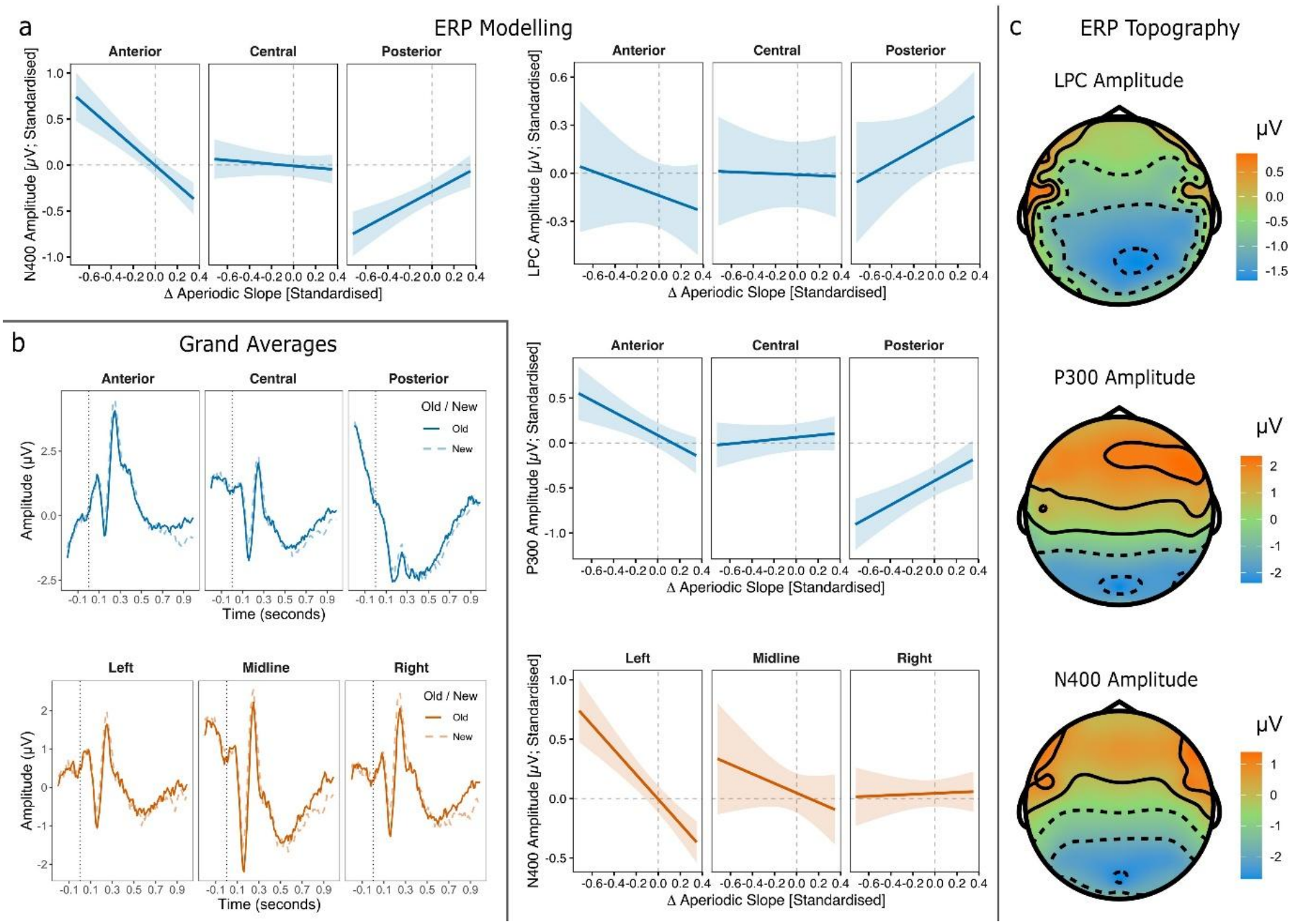
Evoked responses. Note: a) modelled results indicating modulation of P300, N400 and LPC by change in aperiodic slope sagittality (blue) and laterality (orange); b) Grand average ERP waveforms comparing old and new memory items across sagittal (blue) and lateral (orange) topographical regions; c) topoplots of ERP amplitudes at delayed recognition testing.

## Discussion

Here, we characterised the functional role of aperiodic activity around sleep spindles as a driver of memory consolidation. We observed to our knowledge for the first time, modulations in aperiodic activity and Shannon entropy driven by sleep spindle activity, which relate to memory and, importantly, to evoked neural markers of schema conformance and episodic memory recollection.

Our results speak to recent issues in the replicability of foundational data which link elements of oscillatory markers of NREM sleep with memory consolidation (Cordi & Rasch, 2021b, 2021a; Göldi & Rasch, 2019; Németh et al., 2024). Current research indicates that, for example, sufficiently large samples do not show the expected relationships between time in SWS or SWA and memory outcomes (Cordi & Rasch, 2021b). Similar issues have been discussed in attempts to replicate findings related to emotional memory and targeted memory reactivation (Davidson et al., 2021; Wick & Rasch, 2023b). Collectively, these findings have resulted in large-scale efforts at replication, and in attempts to optimise the methodologies common in sleep and memory research (Németh et al., 2024b). Our results offer a further consideration in this broader context; that there may exist other, important markers in sleep neurophysiology which are of relevance in understanding memory consolidation, and which need to be incorporated into theoretical models to lead to a fuller and more robust understanding of the processes involved.

Importantly, our results may also inform our understanding of the role of the sleep spindle, which appears to have a critical role in modulating aperiodic activity in service of memory. This is in keeping with the ideas put forward by Helfrich and Lendner (Helfrich et al., 2021), who suggest that standard NREM signals cannot represent sites of memory consolidation, due to the inherently information-locked, low-entropy nature of an oscillation. Rather, it is argued that the high-entropy, informationally-unlocked aperiodic element of the EEG surrounding oscillatory markers may constitute a more likely candidate as the actual agent of sleep-based memory consolidation. Our results provide a first demonstration of the existence of these aperiodic moments surrounding oscillatory markers of memory consolidation, and link them to memory outcomes. This suggests the need for a reconsideration of both aperiodic activity, and also the established roles of oscillatory markers of memory consolidation.

As such, it is tempting to consider a recontextualization of existing models of sleep and memory consolidation. The sleep spindle plays a central role in active systems accounts of memory consolidation, as a marker of thalamo-cortical communication and a driver of memory from temporary hippocampal dependence to long-term storage in cortex (Rasch & Born, 2013). Our results confirm recent theoretical statements (Helfrich et al., 2021), and suggest that it is important to consider how the sleep spindle, aperiodic slope and spectral entropy may work together in sleep-based memory consolidation. We observed a strong correspondence between aperiodic slopes and spectral entropy across pre-spindle, spindle, and post-spindle periods during NREM sleep, reflecting their shared sensitivity to broadband spectral dynamics. The aperiodic slope quantifies how power decays with frequency, with flatter slopes indicating more broadband, noise-like activity, whereas spectral entropy reflects the uniformity of power distribution across the spectrum. Consistent with this, periods characterised by flatter slopes also showed higher spectral entropy, suggesting more desynchronised and irregular neural activity, while steeper slopes coincided with lower entropy, reflecting more structured spectral organisation. Notably, these dynamics varied systematically across spindle phases: prior to spindle onset, aperiodic slopes were steep, and spectral entropy was low, indicating a more inhibited, synchronised network state. During the spindle, both measures shifted toward increased broadband activity and higher entropy, consistent with transient desynchronisation and heightened excitability that may support spindle generation and cortical–thalamic communication. Following the spindle, spectral features partially returned toward pre-spindle values, suggesting a re-establishment of more synchronised network dynamics. These results highlight how aperiodic activity and spectral complexity jointly index state-dependent shifts in neural population dynamics across the spindle cycle.

These shifts in aperiodic activity and spectral entropy across the spindle cycle may have important implications for memory processing during sleep. Sleep spindles are known to facilitate the transfer of information from hippocampal to neocortical networks, supporting systems-level consolidation (Born & Wilhelm, 2012; Diekelmann & Born, 2010). The transition from a synchronised, low-entropy state before spindle onset to a more desynchronised, high-entropy state during the spindle may reflect a transient increase in cortical excitability that enables the integration of hippocampal inputs and the reactivation of memory traces (Helfrich et al., 2021). The subsequent return to a more synchronised network state after the spindle could stabilise these newly integrated representations within cortical circuits. In this way, fluctuations in the aperiodic slope and spectral entropy are not merely byproducts of changing network activity but may be integral to the dynamic shifts in excitation–inhibition balance and information processing that underlie memory consolidation during NREM sleep.

It is notable that we have revealed a role of spindle-mediated aperiodic activity in NREM sleep as a driver of memory outcomes, and also that we observe a role of this in modulating evoked responses to studied items following sleep. This is likely a result of integration into neural circuits coding for memory, reflected in attentional (P300), schema-conformance (N400) and episodic recollection (LPC) components of the EEG. Research to date has tended to focus on behavioural outcomes, and evoked responses as an outcome of memory consolidation have received relatively less attention. Of particular interest in the present analysis is the modulation of the N400 component, which has recently been described as a mismatch marker in terms of active inference in the brain (Bornkessel-Schlesewsky & Schlesewsky, 2019; Liebherr et al., 2021). This may suggest that not only is the spindle-modulated aperiodic modulation of NREM sleep important for memory, but also that it appears to be of relevance for the incorporation of learned material into the brain’s generative models, as suggested by our evoked potential results. This suggests the possibility, moving forward, of an active inference-informed model of sleep-based memory consolidation, which should be more fully investigated in future research.

Our findings lead to several potential avenues for extension. First and foremost, given that we have found evidence in keeping with the idea that sleep-based oscillations may serve as carrier signals to support an aperiodic computation, it is important that future research more fully delineate the nature of the sleep spindle along these lines as it relates to memory consolidation. Future works could implement protocols designed to increase the amplitude or frequency of sleep spindles, and use these to determine related changes in aperiodic components immediately following the event. This would allow for a fuller understanding of the sleep spindle, and could be scaled up to account for known sleep spindle behaviours, such as spindle trains and their relevance to sleep and memory consolidation. Our work can also inform future inquiry into the nature and functional significance of the aperiodic component of the EEG. The aperiodic slope has been linked to excitation:inhibition balance in the brain, but has also been considered a signal of neuronal noise (Hemmerich et al., 2026); it is not currently clear how our results would be explained under the assumption that the aperiodic slope represents neuronal noise, although given the stochastic nature of neuronal firing, these accounts are not necessarily mutually exclusive. Future work into the functional significance of aperiodic EEG is a promising area for understanding the brain, and sleep-based memory consolidation as a sub-component thereof. Finally, it must be considered that memory consolidation exists within a broader landscape of cognitive and mnemonic processes. Recent works have examined the correspondences between encoding-related oscillatory activity (Gibson et al., 2022) and aperiodic activity (Büchel et al., 2026) with subsequent sleep-based memory processing. Our results extend these findings, by noting that the aperiodic systems continue to perform some mnemonic operation during sleep, although the precise nature of this will need to be elucidated in future research.

It should be noted that we have used a relatively short time window for our calculations of the aperiodic slope. Ideally, a longer time window of 2 – 4 seconds would have been used to calculate the aperiodic slope; however, this was not possible, given the tendency for sleep spindles to cluster into spindle trains with a periodicity of approximately one spindle every three to four seconds (Conessa et al., 2026). As such, a shorter window was used in our work to ensure, as much as was possible, the separation of individual sleep spindles.

Here, we describe a novel mechanism of memory consolidation occurring over sleep – the modulation of aperiodic activity by the sleep spindle. In keeping with recent theoretical works, we note that this coincides with changes in the Shannon entropy of the neural system, and links with memory outcomes. Further, we note that this is represented in both behavioural memory outcomes, as well as in the evoked responses to previously-studied items. Future work is needed to replicate these findings, and to both investigate the nuances of the relationships presented here and to knit them into a broader model of sleep-based memory consolidation.

## Author Contributions

AC: Conceptualisation, data curation, formal analysis, writing—original draft, writing— review and editing; HC: data curation and collection,methodology, visualisation, writing—review and editing; K: Conceptualisation, funding acquisition, methodology, project administration, resources, supervision, writing—review and editing; ZC: Conceptualisation, methodology, writing—original draft, writing—review and editing

